# Spatial, temporal, and parasitic drivers of microbial variation in European honey bees

**DOI:** 10.64898/2026.12.07.771956

**Authors:** Victor Rossier, Thibault Leroy, Philipp Engel, Markus Neuditschko, Vincent Dietemann, Benjamin Dainat

## Abstract

Although the roles of host-associated microbiomes in animal health are increasingly recognized, the factors influencing their variation remain understudied. The microbiome of honey bees is a relevant system to address this gap due to its relatively simple gut microbiota. Our aim was to establish how the ectoparasite *Varroa destructor*, the main threat to honey bee health worldwide, affects the honey bee microbiome. Here, we investigated the honey bee microbiome and the factors explaining its variation in 1,442 European colonies using metagenomic and statistical analyses. We found that location and sampling time were the main drivers of microbiome variation, influencing two thirds of microbiome genera. Parasitism by *V. destructor* made a secondary, but nonetheless significant, contribution. Notably, we identified several pathogens and opportunists that correlated positively with *V. destructor* load, while the core symbiont *Bombilactobacillus* correlated negatively. This observation is compatible with a shift in the microbiome toward dysbiosis, which may be driven by or promote *V. destructor* parasitism. Through the largest metagenomic analysis of honey bee microbiomes conducted to date, we provide robust and generalizable insights about the factors driving variation in the microbiome composition of this ecologically and economically important pollinator.

**Importance statement:** Honey bees are key pollinators, but beekeepers lose many colonies each year, largely because of the parasitic mite *Varroa destructor*. While the microbes that live in honey bees protect them against diseases, we know little about how these communities vary between colonies and whether the mite disrupts them. By reusing genomic data from more than 1,400 colonies across Europe, we show that where and when bees are sampled matters most for their microbial communities. However, colonies carrying more mites also carried more disease-causing microbes and less beneficial gut bacteria. Although the associations between the microbiome and the mite are modest, they point to specific microbes whose role in colony resilience can now be tested.

## Introduction

Host-associated microbiomes are increasingly recognized as major determinants of animal health (Peixoto et al., 2021). Symbiotic microorganisms can enhance host resilience through multiple mechanisms, including food digestion, nutrient provisioning, immune modulation, and complex behaviors (Lynch & Hsiao, 2019; McFall-Ngai et al., 2013). For instance, insects directly recruit defensive molecules from their symbionts to defend themselves against pathogens (Van Arnam et al., 2018). Moreover, microbiome plasticity and host-microbiome interactions enable rapid responses and adaptation to changing environments (Li & King, 2025; Voolstra & Ziegler, 2020). Upon dysbiosis, the disruption of the balanced state between insect hosts and their microbiome, beneficial microbes often decline in favor of opportunistic pathogens, undermining host health and contributing to diseases (Engel & Moran, 2013; Cho & Kang 2025; Maes et al., 2016). Despite a growing interest in host-microbiome interactions, further research is needed to identify the sources of microbiome variation, particularly in the case of dysbiosis, in order to improve animal health and resilience (Peixoto et al., 2021).

The microbiome of the honey bee *Apis mellifera* (Fig. 1) is a relevant and tractable system for studying how microbiome variation, including dysbiosis, influences host health (Zheng et al., 2018; Anderson & Ricigliano, 2017). Its relevance stems from the ecological importance of honey bees as essential pollinators (Klein et al., 2007; Hung et al., 2018), whose health is increasingly threatened (Goulson et al., 2015; Popovska Stojanov et al., 2021) and strongly influenced by their microbiome (Motta & Moran, 2024; Raymann & Moran, 2018). The

**Figure 1.**
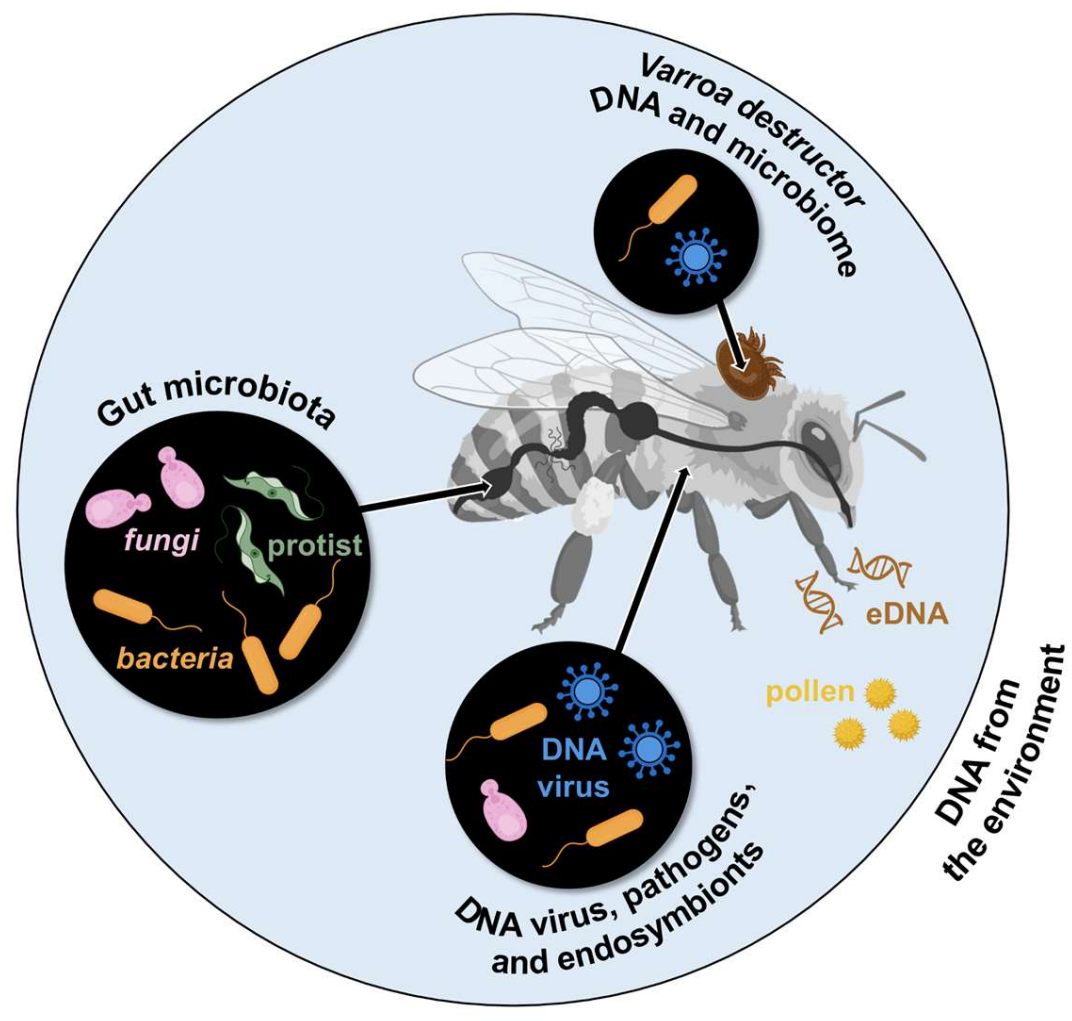
The honey bee-associated microbiome obtained from genomic data of pooled workers includes i) the gut microbiota and microorganisms found in the honey bee hemolymph such as DNA viruses, pathogens, and endosymbionts; ii) DNA from the environment (eDNA) such as pollen from plants or DNA from various organisms, which can be found on the surface of the honey bees and the mites or in their digestive tract; iii) the ectoparasitic mite *Varroa destructor*, including its microbiome. This broad microbiome definition is inspired by Berg et al., 2020. Figure created using BioRender.com.

European honey bee microbiome is tractable because of the limited complexity of its gut microbiota, which is dominated by five core genera and involved in nutrient digestion and detoxification (Kešnerová et al., 2017; Zheng et al., 2016, 2019), modulation of immune system responses (Horak et al., 2020), mediation of pathogen defense (Steele et al., 2021), and enhancement of learning and memory (Zhang et al., 2022a; Cabirol et al., 2026), and social interactions among nestmates (Liberti et al., 2022). In addition to these gut symbionts, a wide diversity of pathogens has been described in honey bees (Engel et al., 2016), including bacteria (Forsgren, 2010; Genersch, 2010; Lang et al., 2022; Mouches et al., 1983; Raymann et al., 2018), fungi (Higes et al., 2007; Aronstein & Murray, 2010), trypanosomatid protists (Schaub, 1994), and viruses (Hartmann et al., 2015; Martin & Brettell, 2019). Under dysbiotic conditions, these microorganisms can proliferate and contribute to increased colony mortality (Maes et al., 2016). Despite the honey bee microbiome being one of the best characterized host-associated microbial systems, large-scale studies examining the drivers of its variation, in particular pathogens and parasites, are lacking (Almeida et al., 2023; Bridson et al., 2022; Kešnerová et al., 2020; Papp et al., 2022).

Among these parasites, the ectoparasitic mite *Varroa destructor* is an important candidate driver of microbiome variation and dysbiosis because of its lifecycle and impact on host health. Primarily through its role as a vector of viruses and bacterial pathogens, *V. destructor* is the most serious threat to honey bees worldwide (Dietemann et al., 2012; Traynor et al., 2020; Morfin et al., 2023). By feeding on honey bee hemolymph and fat body tissues (Han et al., 2024; Piou et al., 2023), *V. destructor* mites may facilitate the transmission of microorganisms (Hubert et al., 2015, 2016). In addition to its role as a pathogen vector, *V. destructor* has been investigated in several studies for its potential associations with honey bee microbiome composition (Arredondo et al., 2025; Hubert et al., 2017; Kim et al., 2023; Wang et al., 2025). Notably, lower *V. destructor* loads have been consistently associated with higher abundances of *Lactobacillaceae* (Hubert et al., 2017; Pitek et al., 2025; Tejerina et al., 2020; Wang et al., 2025). By contrast, associations involving other taxa remain inconsistent across studies, both in direction and magnitude (Hubert et al., 2017; Wang et al., 2025). These discrepancies likely reflect the limited sample sizes and restricted geographic and temporal coverage considered, which hinder the generalization of current findings about *V. destructor*-microbiome interactions (Hubert et al., 2016).

The gut microbiota may also be associated with the various resistance behaviors expressed by honey bee colonies against *V. destructor* via the microbiota-gut-brain axis, which has recently been revealed in insects (Liberti et al., 2024; Liberti & Engel, 2020). These resistance behaviors include the uncapping and recapping of brood cells (a trait called recapping), hygienic behavior involving the removal of infected brood, and disruption of mite reproduction, which can be quantified directly via the decreased mite reproduction trait (DMR, von Virag et al., 2022; Guichard et al., 2020). Although resistance traits are thought to involve neuronal, olfactory, developmental, and immune pathways, the limited overlap in associated genetic markers found across studies (Eynard et al., 2024a; Guichard et al., 2022; Mondet et al., 2020) suggests other underlying mechanisms. The honey bee gut microbiota has been shown to increase the proportion of neuroactive metabolites in the brain and affect pathways underlying sensory perception, which is essential for most honey bee behaviors (Cabirol et al., 2024; Liberti et al., 2022; Zhang et al., 2022b), including *V. destructor* resistance (Mondet et al., 2020; Mondet et al., 2021; Wagoner, 2023). While three recent studies have investigated associations between the honey bee microbiome and hygienic behavior (De Iorio et al., 2026; Tola et al., 2025; Wang et al., 2026), the potential impact of microbiome variation on *V. destructor* resistance traits remains largely unexplored.

Here, we exploit the largest publicly available genomic dataset of pooled honey bee workers (Eynard et al., 2024a) to identify factors (temporal, spatial, and linked to *V. destructor* parasitism) explaining honey bee microbiome variation. Since these samples consist of whole bees, they encompass both host and associated microbial DNA. RNA viruses were not included in the study, as no transcriptomic data was generated. Using metagenomic taxonomic classification, we provide large-scale profiling of the honey bee microbiome across five European countries. We then assessed the associations between season, year, location, and *V. destructor*-related phenotypes (recapping, DMR, and two *V. destructor* load metrics, one based on mite counts and the other on read counts) and microbiome composition. To understand which parts of the microbiome are associated with environmental or *V. destructor*-related variables, we searched for associations between these variables and microbial genera, as well as known honey bee pathogens. Overall, this large-scale metagenomic study provides robust and generalizable insights into the sources of honey bee microbiome variation, highlighting microbial signatures linked to host vulnerability and resilience.

## Methods

In this study, we reanalyzed the genomic data and *V. destructor*-related colony phenotypes (*V. destructor* load, recapping, and DMR) from 1,513 colonies sampled in France, Switzerland, Netherlands, Luxembourg, Sweden, and New Zealand by Eynard et al. (2024a; Fig. 2). The samples consisted of 300-500 pooled honey bee workers, which are more accurate representations of honey bee colonies than single individuals. Compared to the original study, our work explicitly focused on the non-bee sequencing reads, *i.e.* those that did not map to the honey bee genome, in order to identify associations between the honey bee microbiome (Fig. 1), the *V. destructor*-related phenotypes, as well as sampling year, season, and location. Because preliminary analyses revealed the microbiomes of New Zealand colonies to be outliers, we excluded them from subsequent analyses, which provided a more homogeneous spatial distribution. The final dataset comprised 1,442 European colonies from 149 apiaries sampled once between June and October in 2016, 2017 or 2018.

**Figure 2.**
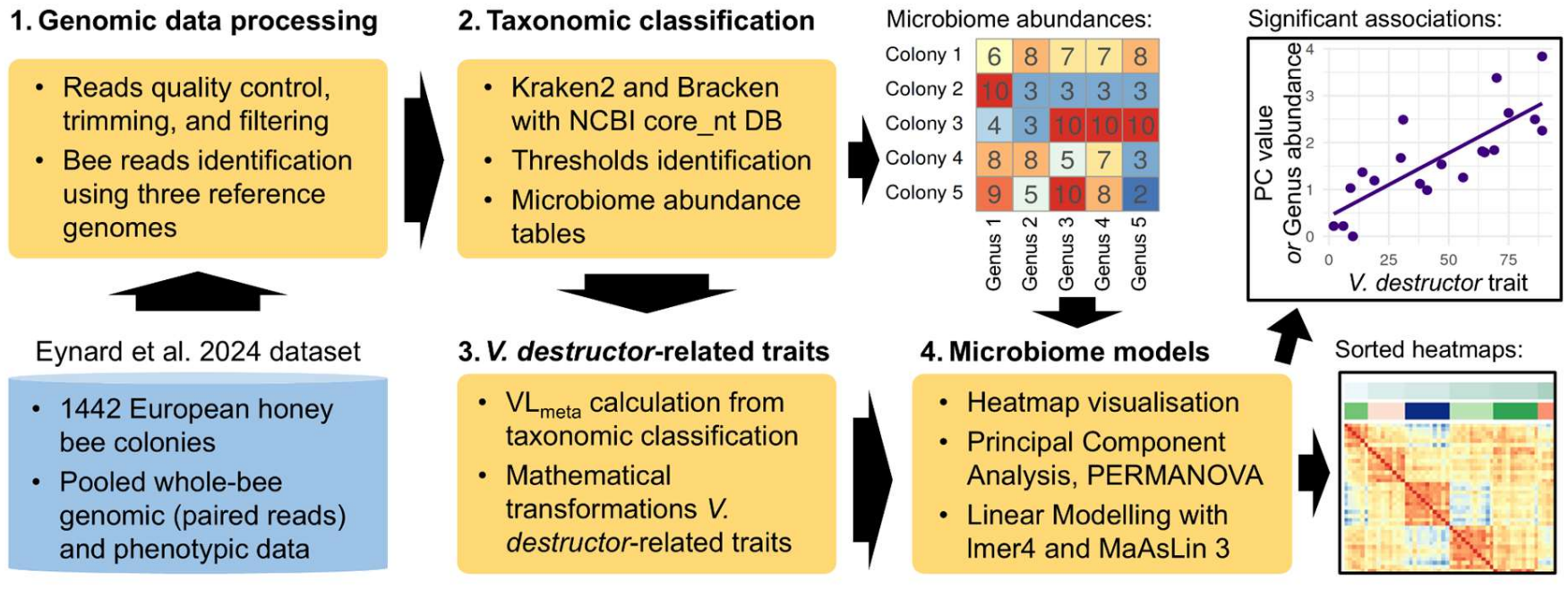
Overview of the bioinformatic pipeline used in this study. VL_count_: *V. destructor* load quantified by washing adult bees with detergent; VL_meta_: genomic-derived metric of *V. destructor* load; PC: principal component.

### Genomic data preprocessing

Raw DNA libraries were downloaded from NCBI and their quality was assessed using FastQC v0.12.1 and MultiQC v1.28.3. Adapter sequences (TruSeq3–PE–2) and poly–G tails, defined as at least ten consecutive guanines and a known Illumina sequencing artifact (Andrews 2016), were removed using Cutadapt v4.4, and resulting reads shorter than 50 bp were then discarded.

Honey bee reads were identified by aligning libraries using Bowtie2 v2.5.1 against three reference honey bee genomes from diverse European lineages: the *A. mellifera* reference genome Amel_HAv3.1 (GCA_003254395.2; DH4 line with mixed European ancestry; Wallberg et al., 2019), *A. mellifera mellifera* (GCA_003314205.2, Eynard et al., 2024b), and *A. mellifera caucasica* (GCA_013841205.1; Yokoi et al., 2022). Completely unmapped paired reads, *i.e.* for which neither mate mapped to any of these reference genomes, were assumed to be non-bee reads. They were extracted using Samtools v1.19.2 (*i.e.* samtools view -f 12) and used in the subsequent metagenomic analyses.

### Metagenomic taxonomic classification

Next, the non-bee reads were taxonomically classified using Kraken2 v2.1.3, and abundance estimation was performed at the genus level using Bracken v2.9 (Lu et al., 2017, 2022; Wood et al., 2019). Because of the taxonomic diversity of the honey bee microbiome and the importance of comprehensive taxonomic representation for accurate classification (Liu et al., 2024; Marcelino et al., 2020; Wright et al., 2023), we used the NCBI Core Nucleotide Database (core_nt, version of 15 October 2025) as reference database. Although missing the intergenic regions, this database maximizes the taxonomic coverage against memory size, thus speeding up the classification process.

To maximize classification accuracy, we applied thresholds to the Kraken2 confidence score (0.25) and to the genus relative abundance, *i.e.* limit of detection (LoD, 5 × 10^-6^). These thresholds were determined using rarefaction (Schloss, 2024) and precision-sensitivity analyses, based on sets of known bee-associated taxa (Daisley & Reid, 2021), and effectively removed the effect of library size on taxon richness (Supp. Note 1).

The abundance table representing the microbiome of European honey bees was constructed through the following steps: (i) Bracken output files were parsed and relative abundance values were computed (Supp. Note 1), (ii) relative abundances below the LoD were removed, (iii) only genera present in at least 5% of colonies were retained (Supp. Note 1) to reduce the number of statistical tests, focusing on the biologically most meaningful associations (Neu et al., 2021; Nickols et al., 2026), (iv) *Varroa* was removed because it is a phenotype, (v) the filtered table was pivoted to have genera as columns and colonies as rows, and (vi) missing or zero values, corresponding to abundances below the LoD, were imputed with ½ LoD (Mallick et al., 2021). Finally, relative abundance values were log-transformed.

### Co-abundance network analysis

To visualize the interaction between pathogens and other microbiome members and monitor their prevalence over time and space, we included the pathogens catalogued in the Beebiome database (Rech de Laval et al., 2025) that were detected in our dataset. We also included the recently described bacterium *Paenibacillus melissococcoides* (Ory et al., 2023). Because these honey bee pathogens are defined at the species level and most were detected in less than 5% of colonies, they were analyzed separately. Pathogen relative abundances were computed using the same approach as for genera (see the “metagenomic taxonomic classification” subsection), except that Bracken was run at the species level and that no prevalence filtering was applied.

The co-abundance network was built using 91 taxa, including microbiome genera, pathogen species, and *Varroa*. Four genera were removed from the original abundance table because all of their detected descendant species were included in the 14 pathogen species. Pairwise Pearson correlations were calculated across the abundance profiles of the 91 taxa. To assess the consistency between correlation measures, Spearman correlations were also calculated, revealing a very high correlation between Spearman and Pearson correlation matrices (r = 0.98, p = 0.001), as assessed using a Mantel test implemented in the R package “metan”. Based on the Pearson correlations, four co-abundance networks were constructed using thresholds of ≥ 0.2 and ≥ 0.3 for positive correlations, and ≤ −0.2 and ≤ −0.3 for negative correlations. The resulting networks were visualized using Cytoscape 3.8.0 (Shannon et al., 2003). Each node represents a taxon: its color indicates the taxonomic group, its size the mean log relative abundance, and its pie chart the proportion of colonies in which the taxon was detected (prevalence). Edges connecting nodes represent pairwise correlations, with edge width proportional to the absolute correlation coefficient.

### Varroa destructor-related traits

For recapping and DMR, the transformed values with logit and empirical Bayes, respectively, from Eynard et al. (2024a) were reused. For *V. destructor* load, in addition to the classical mite count phenotype (VL_count_) acquired by washing adult bees with detergent (Dietemann et al., 2013), we included a genomic-derived metric (VL_meta_) because it should be less affected by the observer and is readily available with such pooled sequencing data. We did not reuse the genomic-derived metric from Eynard et al. (2024a) because it was not available for all colonies (Supp. Fig. 1A) and required an additional bioinformatics step. VL_meta_ consists of the log ratio between the number of reads assigned to *Varroidae* and the number of honey bee reads, mapped to one of the three reference genomes or classified as *Apidae*. By relying on a log ratio transformation, VL_meta_ accounts for the compositional nature of metagenomic datasets (Gloor et al., 2017).

To satisfy the normality assumption of linear models, both *V. destructor* load measures were log-transformed after replacing zero values by 0.9 × the minimum non-zero value for each metric (Supp. Fig. 1A; Park, 2024). Indeed, zeros were interpreted as values below the LoD, *i.e.* sampling zeros, rather than true absence of mites, which is unlikely at colony scale. Moreover, this approach was found to maximize normality and reduce the effect of zeros on associations in preliminary tests.

### Statistical analysis of microbiome and phenotype associations

To quantify the relative contributions of environmental factors (season, year and location) and *V. destructor*-related traits (VL_count_, VL_meta_, recapping, and DMR) to microbiome variation, we first computed matrices of pairwise correlations (Pearson) between microbiome profiles across colonies. We then visually inspected these matrices using heatmaps computed in R with the pheatmap function (R Core Team, 2026; Kolde, 2025). Season was captured as a continuous variable indicating the day of the year (1–365) on which each colony was sampled, and location was defined by the apiary and region in which the colony was located (149 apiaries spread over 10 regions in France, and four other countries, as shown in Fig. 6B).

We then searched for significant associations between these factors and the main axes of microbiome variation. These were identified by reducing the dimensionality of the microbiome abundance table using a principal component analysis (PCA). The associations between the main principal components and our factors of interest were modeled with linear mixed models implemented in the R package “lme4”. To assess the association significance between *V. destructor*-related traits and the microbiome composition, each trait was modeled individually with day of year, year, and region as fixed effects, and apiary as a random effect. To correct for multiple testing, p-values were adjusted using the Bonferroni method by multiplying each p-value by the number of tested principal components.

To quantify the variance explained by each factor and confirm the associations identified in the previous analysis, we conducted permutational multivariate analyses of variance (PERMANOVA) on the microbiome abundance table using Euclidean distance and the R package “vegan”. We used the 1,301 colonies from 136 apiaries without any missing *V. destructor*-related trait value. As colonies from the same apiary are not independent, and because region and sampling date were largely nested within apiaries, analyses were conducted at two levels. At the colony level, the model included all *V. destructor*-related traits, as well as sampling year, day of year, and apiary. Permutations were restricted within apiaries, so that these effects reflected differences among colonies of the same apiary. To assess between-apiary effects, including region, colonies were grouped by combination of apiary and sampling date. Microbiome profiles and covariates were averaged per combination. This model included all *V. destructor*-related traits, sampling year, day of year, and region. In both models, the significance of each term was assessed using marginal tests (each term was tested after accounting for all the others), with 9,999 permutations.

Finally, we investigated which specific microbiome genera were associated with environmental and *V. destructor*-related traits using linear mixed models implemented in MaAsLin 3 (Nickols et al., 2026). MaAsLin 3 tests associations at both the abundance and prevalence levels and partially accounts for compositionality by centering the slope (effect size) of each genus to the median slope across all genera. Both models included sampling year and day of year as fixed effects, and apiary as a random effect. To model the association with spatiotemporal factors, region was included, while each *V. destructor*-related trait was tested separately.

## Results

### Large-scale metagenomic profiling of the European honey bee microbiome

To profile the European honey bee microbiome (Fig. 1), we conducted large-scale, reference-based metagenomic analyses of publicly available genomic data from 1,442 European honey bee colonies (Eynard et al., 2024a). On average, 6.2% (mean: 2.2M per colony; SD: 1.0M) of quality-filtered paired-end reads did not map to any of the three honey bee reference genomes (Supp. Fig. 3A). Of these non-bee reads, 61.3% (SD: 6.0%) were taxonomically classified (Supp. Fig. 3B).

**Figure 3.**
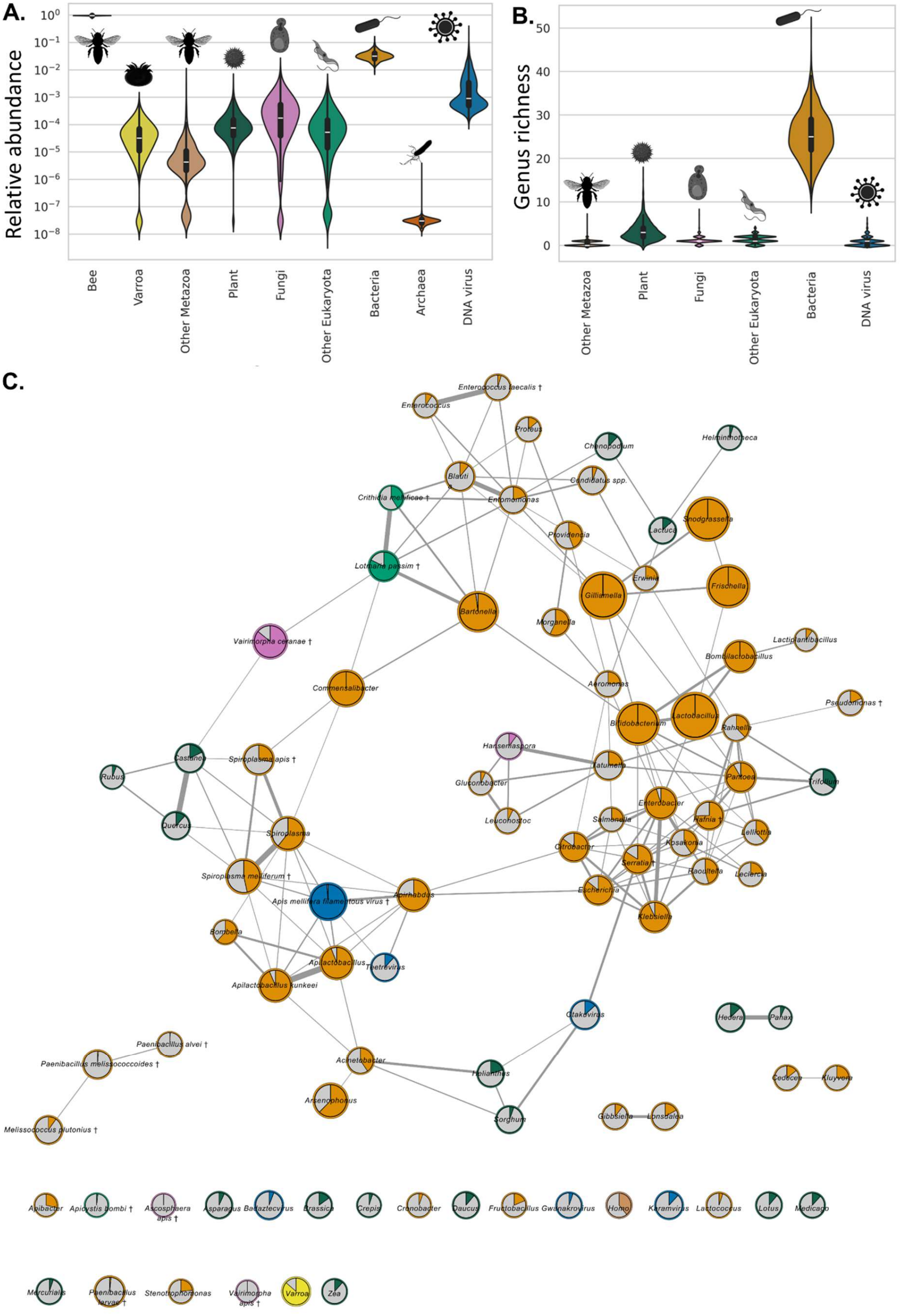
Composition and co-abundance structure of the European honey bee microbiome. A) Relative abundance and B) diversity (genus richness) of key taxonomic groups, selected to represent the main components of the honey bee microbiome while covering all life, across 1,442 European honey bee colonies. C) Co-abundance network of 91 taxa. Pathogen species are indicated with †. Edges connect taxa whose abundances display positive correlations ≥ 0.3 Pearson *r*, and edge width is proportional to correlation strength. Nodes are colored according to their taxonomic group, as in panel A, and their size is proportional to the mean log relative abundance. Pie charts show taxon prevalence in colonies.

*Bacteria* was by far the most abundant taxonomic group detected after honey bees, with a mean relative abundance (RA_mean_) of 0.034 (SD: 0.013; Fig. 3A), which accounted for 88.2% of the taxonomically-classified non-honey bee reads. *Bacteria* was also the most diverse group, with a mean genus richness of 25.4 (SD: 5.4) and representing an average of 74.1% (SD: 6.1%) of all genera detected per colony (Fig. 3B). DNA virus constituted the second most abundant non-honey bee taxonomic group (RA_mean_: 0.004; Fig. 3A). The remaining reads were eukaryotic (RA_mean_: 0.001) and included fungi, plants, and protists (Fig. 3A). Although relatively few reads mapped to *V. destructor* (Fig. 3A), they provided sufficient information to derive a new metagenomic-based metric for mite load (VL_meta_). VL_meta_ displayed a strong correlation with a previously described mtDNA-based mite load measure (Pearson *r* = 0.98) and with manual mite counts (Pearson *r* = 0.78, VL_count_; Supp. Fig. 1B).

We defined the European honey bee microbiome as comprising all genera detected above LoD in at least 5% of colonies. The 80 genera that constitute the microbiome, along with an additional 10 known honey bee pathogens and *V. destructor*, are displayed using a co-abundance network (Fig. 3C). This network forms two large clusters. The right cluster centers on the core gut bacteria and splits into two subclusters. The first comprises *Gilliamella*, *Snodgrassella* and *Frischella*, which are the primary colonizers of the ileum and pylorus. The second subcluster comprises the rectum colonizers *Lactobacillus*, *Bombilactobacillus* and *Bifidobacterium*, and is connected to a dense group of Enterobacterales (e.g. *Hafnia* and *Serratia*), as well as four fermenting genera: the yeast *Hanseniaspora* and the bacterial genera *Tatumella*, *Gluconobacter* and *Leuconostoc*. The left cluster contains environmentally acquired genera, such as *Apilactobacillus* and *Bombella*. The non-core genera *Commensalibacter* and *Bartonella* are located between these two main clusters and were detected in all 1,442 and 1,413 colonies, respectively. These genera are connected to three pathogens: the microsporidian *Vairimorpha ceranae* (syn. *Nosema ceranae*), and the trypanosomatids *Lotmaria passim* and *Crithidia mellificae*. The three bacteria associated with European foulbrood form a separate cluster comprising the causative agent *Melissococcus plutonius* and the secondary invaders *Paenibacillus alvei* and *Paenibacillus melissococcoides*. Most plant and viral taxa are either unconnected or weakly connected. Using a correlation threshold of ≥0.2 instead of ≥0.3 produced a denser network with comparable clustering patterns (Supp. Fig. 4).

**Figure 4.**
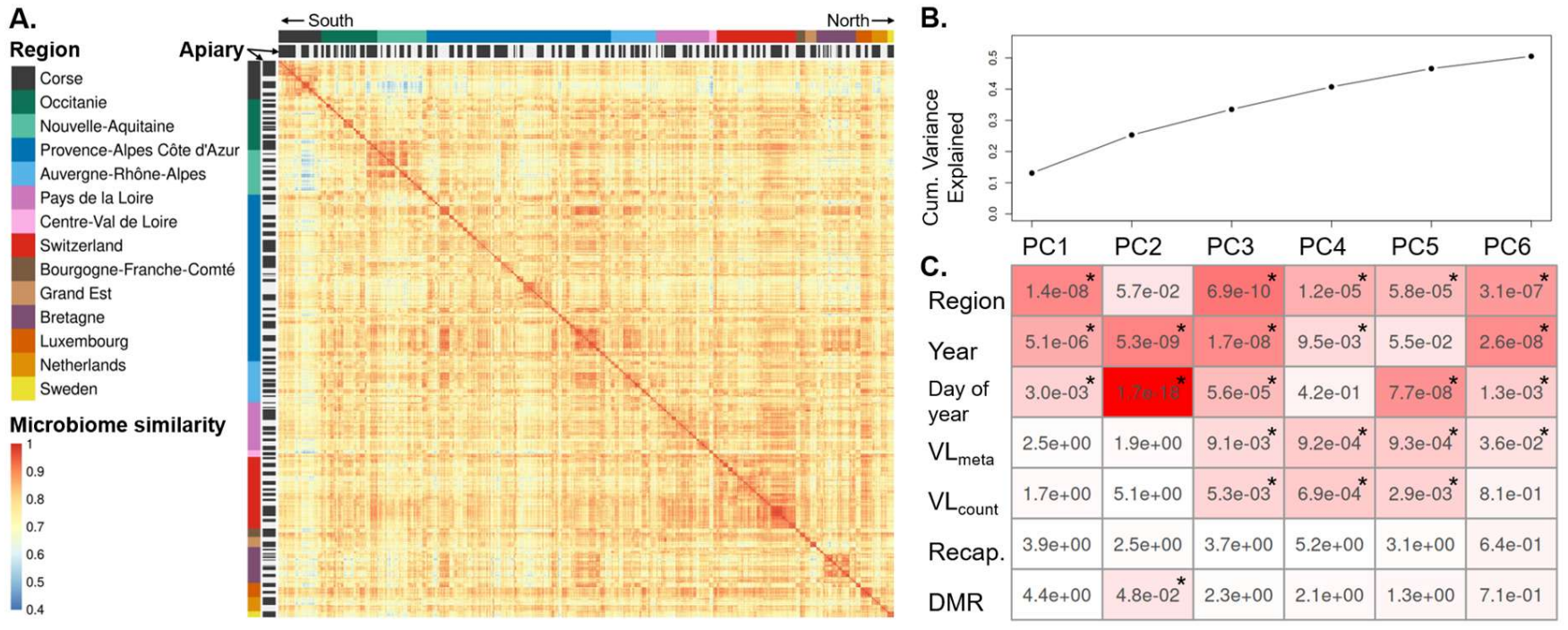
The factors explaining the variation of the European honey bee microbiome. A) Heatmap displaying pairwise microbiome correlations between honey bee colonies. Colonies were ordered by apiary and geographically by region from south to north. Regions that are not countries are in France. B) Cumulative variance explained by the first six principal components (PCs). C) Significance of associations (adjusted p-values) between the microbiome-derived principal components, covariates, and *V. destructor*-related traits. For categorical variables (region, year), only the lowest adjusted p-value is reported. Asterisks indicate significant adjusted p-values (<0.05).

### Location and time are the primary factors of microbiome variation

We next assessed which factors (season, year, location, *V. destructor* load, recapping, and DMR) were associated with the variation in microbiome composition, and how much variation each explained. To this end, we combined visual inspection of pairwise microbiome similarity heatmaps, statistical modeling of the main axes of microbiome variation, and PERMANOVA analysis of microbiome abundances. Heatmaps, ordered geographically from south to north, revealed clustering at both region and apiary levels (Fig. 4A). Some regions, such as Switzerland or Corsica (France), formed distinct microbiome clusters. Likewise, ordering colonies by sampling date revealed temporal structures (Supp. Fig. 5). No clustering was observed when correlation heatmaps were ordered by *V. destructor* load, recapping, or DMR (Supp. Fig. 6).

**Figure 5.**
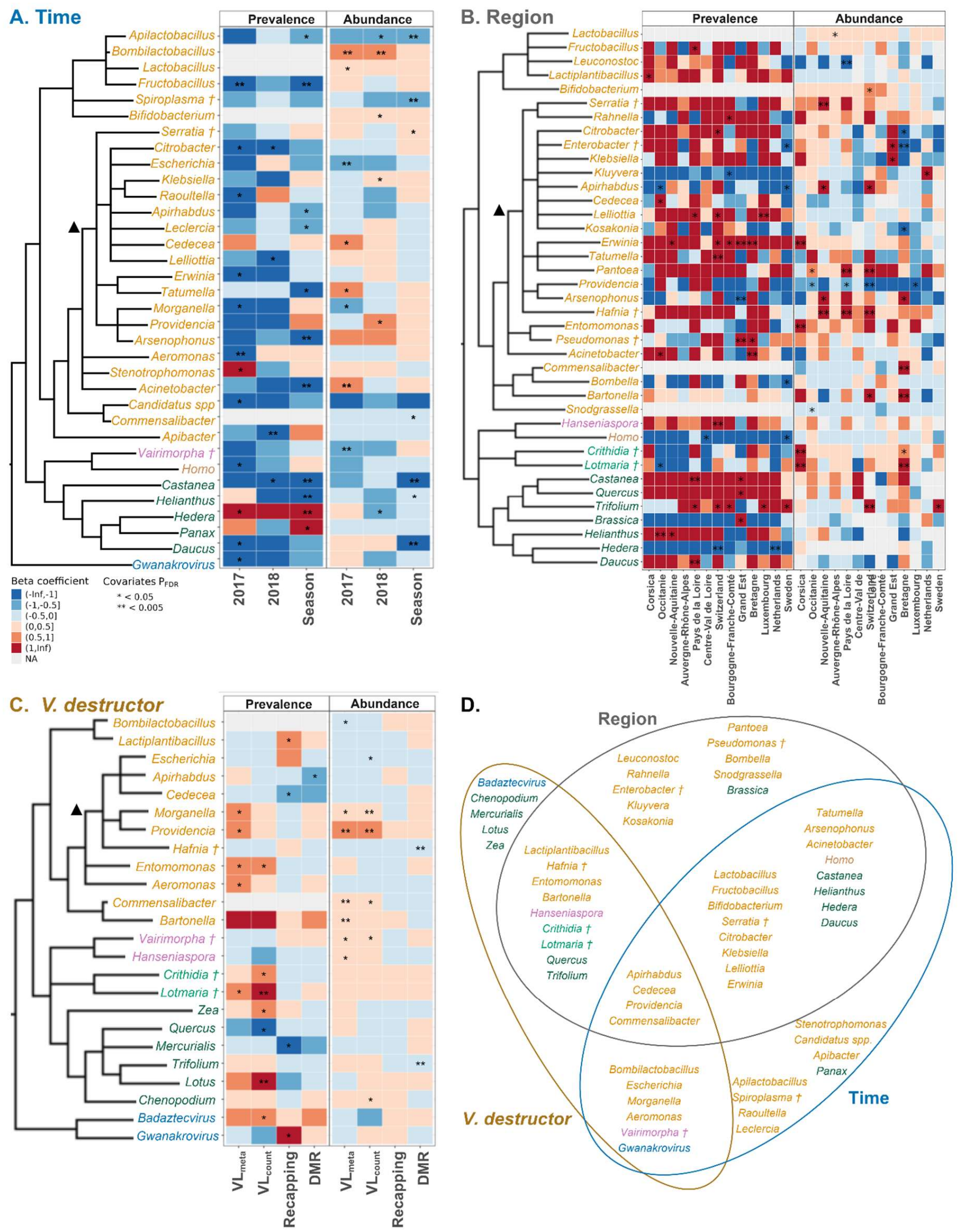
**Microbiome genera associated with sampling time, region, and *V. destructor*-related traits**. Significant associations (q-value < 0.05, indicated by asterisks) either by prevalence or abundance were inferred using linear mixed models. Positive and negative associations are indicated in red and blue tones, respectively. Genera are ordered according to the NCBI taxonomy tree and label colors indicate taxonomic groups as in Fig. 3. A) Sampling year (2017 and 2018 relative to 2016) and season. B) Region, each relative to Provence-Alpes-Côte d’Azur, the region with the most colonies. C) *V. destructor* load (VL_meta_ and VL_count_) and resistance traits, recapping and decreased mite reproduction (DMR). D) Venn diagram of genera significantly associated with sampling time, region, and *V. destructor*-related variables. Pathogen genera are indicated with †. Black triangles indicate the Enterobacterales clade.

**Figure 6.**
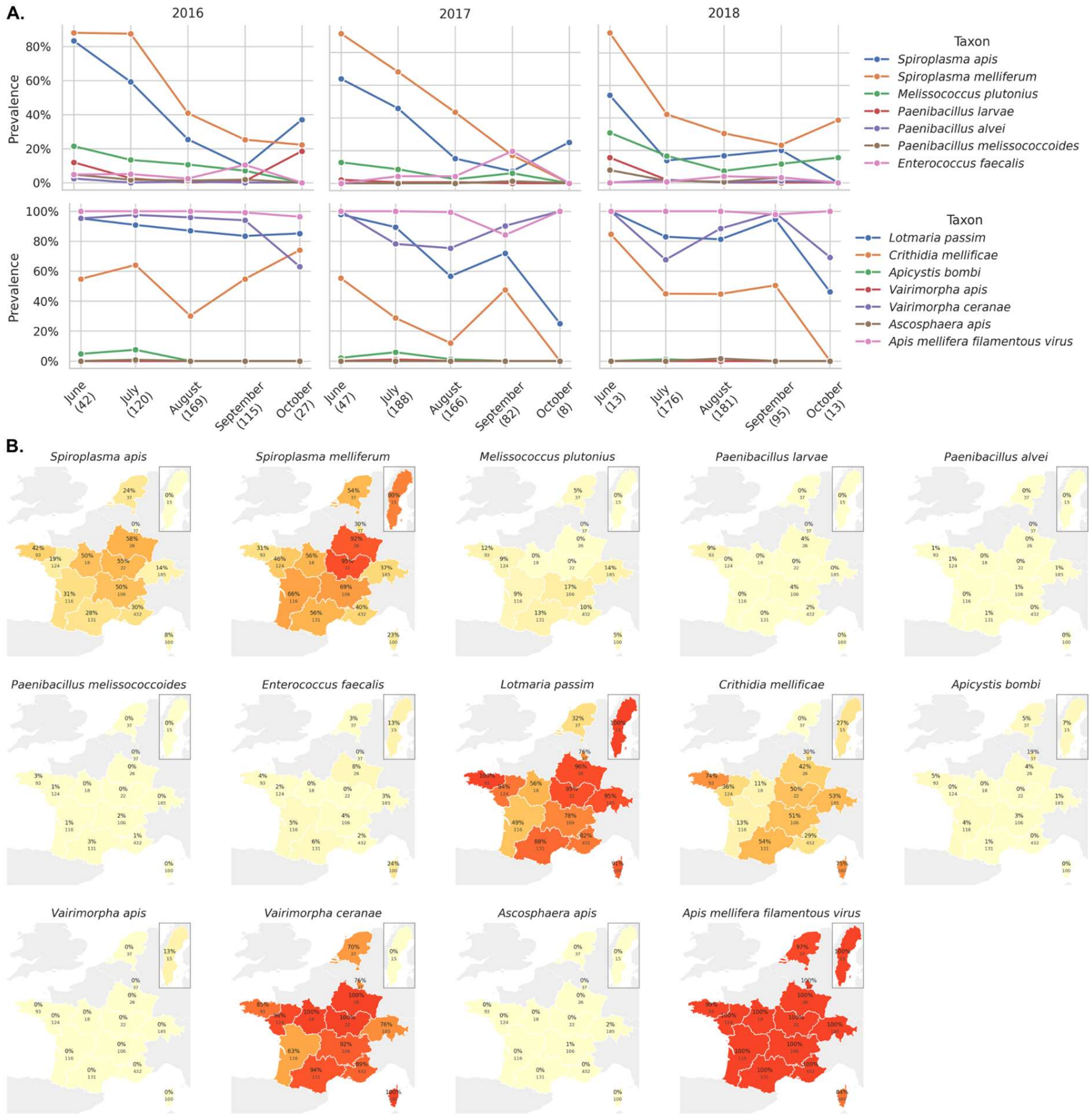
Prevalence of known honey bee pathogens through A) time and B) space. Numbers below the months in A) and below the percentages in panel B) indicate the number of colonies used to calculate the prevalence.

To test these patterns, we fitted linear mixed models to the first six microbiome principal components, which together explained over 50% of the total variance (Fig. 4B). Region (10 in France, and four other countries), sampling year, and season (sampling day) were significantly associated with five principal components (adjusted p < 0.05; Fig. 4C). Although the heatmaps showed no clustering by *V. destructor* load or DMR, both were significantly associated with several principal components (Fig. 4C). VL_meta_ was associated with four principal components, VL_count_ with three, DMR with one, and recapping with none.

We then quantified the variance explained by each factor using PERMANOVA, at two levels (Supp. Table 1). At the colony level, the model explained 62% of the total variance in microbiome composition. Apiary was the main factor (53%) followed by year (0.6%) and season (0.5%). *V. destructor* load (VL_count_ and VL_meta_) and DMR were significantly associated with microbiome composition, consistent with the principal component models, but each explained less than 0.1% of the variance. Recapping was not significantly associated with the microbiome. As most apiaries were sampled on the same date, we repeated the analysis at the level of the apiary, specifically on the mean microbiome profiles for each combination of apiary and sampling date (n = 164). At this level, the model explained 38% of the variance. Region was the main factor (23%), followed by year (3%), season (3%) and DMR (1%). Neither *V. destructor* load nor recapping explained a significant proportion of the variation.

### Most microbial genera vary with time, region, or *V. destructor* parasitism

To identify the genera underlying these microbiome-scale associations, we fitted genus-level linear mixed models testing associations with sampling year, season, region, and *V. destructor*-related phenotypes. At both prevalence and abundance levels, nearly three quarters of the genera (58 of 80) were significantly associated (q-value < 0.05) with at least one variable (Fig. 5D). Most of them (31) were associated with two types of variables (time, region, *V. destructor*), whereas four—*Apirhabdus*, *Cedecea*, *Providencia*, and *Commensalibacter*—were associated with all three. Two thirds of genera (53) were significantly associated with either time or region .

Sampling time was associated with 34 genera, 19 through abundance and 23 through prevalence (Fig. 5A). Compared with 2016, 19 genera differed in 2017 and 10 in 2018, while 15 varied with season. Region was associated with the largest number of genera, mainly through prevalence (Fig. 5B). Compared with Provence-Alpes-Côte d’Azur, the region with the most colonies, 39 genera differed significantly in at least one region (25 through prevalence, 22 through abundance).

Because sampling time and location strongly affected microbiome composition (Fig. 4; Fig. 5A and B; Supp. Fig. 5) and were correlated with *V. destructor*-related traits (Supp. Fig. 2), they were included as covariates when modeling the association between *V. destructor*-related traits and microbiome genera to limit confounding effects. More than a quarter of genera (24) were significantly associated with *V. destructor*-related phenotypes (Fig. 5C). Ten and 13 genera were significantly associated with VL_meta_ and VL_count_, respectively. Seventeen were significantly associated with either load metrics and six with both. Most significant genera, 9 for VL_meta_ and 11 for VL_count_, were positively associated with *V. destructor* load. They included the eukaryotic pathogens *Lotmaria*, *Crithidia* and *Vairimorpha* (syn. *Nosema*), as well as the bacterial genera *Bartonella*, *Commensalibacter*, *Entomomonas*, *Morganella*, and *Providencia*. Only three genera were negatively associated with mite load: the core symbiont *Bombilactobacillus*, *Escherichia*, and *Quercus* (oak tree).

Consistent with the results of the principal component analysis (Fig. 4C), recapping and DMR were associated with a smaller fraction of the microbiome than *V. destructor* load. Specifically, four genera were significantly associated with recapping and three with DMR (Fig. 5C). The bacterial genus *Lactiplantibacillus* and the bacteriophage *Gwanakrovirus* (*Caudoviricetes*) showed positive correlations, while the genera *Cedecea*, *Apirhabdus*, and *Hafnia* correlated negatively with these *V. destructor*-resistance traits.

### Pathogen surveillance through time and space

We next examined the prevalence of the 14 pathogen species included in the network (Fig. 3C) across years, seasons, and regions (Fig. 6). Because most of these taxa were detected in too few colonies for reliable linear modeling, we describe their prevalence patterns visually. Among the bacterial brood pathogens, *M. plutonius*, the causative agent of European foulbrood, peaked in June (up to 31% of colonies) and declined over the season, except in 2018, when its prevalence rose again in autumn. It reached a prevalence of 5–17% in most regions but was absent from north-central France and Sweden (Fig. 6B). The secondary invaders *P. alvei* and *P. melissococcoides* followed similar seasonal and spatial patterns, but at lower prevalence. *Paenibacillus larvae*, the causative agent of American foulbrood, was less prevalent than *M. plutonius*, showed no clear seasonality, and was restricted to fewer regions (Brittany and eastern France). *Spiroplasma* spp. showed strong seasonal variation, with high prevalence in early summer followed by a steep decline in August–September (Fig. 6A). This pattern was also captured at the genus level, where *Spiroplasma* abundance was significantly negatively associated with season (Fig. 5A). *Vairimorpha apis* (syn. *Nosema apis*) was detected only in Sweden, whereas *V. ceranae* was found at relatively high prevalence across all regions except in Sweden, with no consistent seasonal pattern across years. The genus *Vairimorpha* was significantly less abundant in 2017, which is not reflected in the prevalence patterns (Fig. 5A, Fig. 6A). The trypanosomatids *L. passim* and *C. mellificae* varied strongly across regions and over time, without a consistent seasonal pattern. At the genus level, both *Lotmaria* and *Crithidia* were significantly more abundant in Brittany and Corsica (Fig. 5B). *Ascosphaera apis*, the agent of the common brood disease chalkbrood, was almost completely absent.

## Discussion

Although host-associated microbiomes play a central role in animal health, the general mechanisms driving microbiome variation and dysbiosis remain poorly understood, particularly in relation to parasitism and host resilience. Here, we present the results of large-scale metagenomic profiling of 1,442 honey bee colonies, which we used to describe the microbiome of European honey bees and investigate its association with parasitism by *V. destructor*. First, using dimensionality reduction and statistical modeling, we showed that geographic location and temporality are the factors most strongly associated with microbiome variation. Still, *V. destructor* load and, to a lesser extent, the *V. destructor* resistance trait DMR, were also found significantly associated. Second, using linear mixed models designed for microbiome analysis, we further identified that two-thirds of microbiome genera correlated with temporal or spatial factors, one-fifth with *V. destructor* load and a few with resistance traits. While causal relationships cannot be established here, the scale of this dataset enables robust and generalizable conclusions about the relative contribution of environmental variables and the interplay between *V. destructor* parasitism and honey bee microbiome composition.

Consistent with previous work (Hroncova et al., 2015; Kešnerová et al., 2020; Li et al., 2022), geographic location (apiary and region) and temporality (year and season) emerged as important factors shaping microbiome composition. Indeed, region, year, and season were significantly associated with five out of the top six microbiome-derived principal components, explaining 23%, 3%, and 3% of the variance at the apiary level, respectively. At the colony level, most of the variance was explained by apiaries (53%), which is understandable given that most apiaries were sampled on the same date, making it difficult to distinguish between temporal and geographic factors. In terms of genera, half of them were significantly associated with at least one region, while 42% were associated with the sampling date. *V. destructor* load showed a more modest but significant association with the microbiome, correlating with four microbiome-derived principal components and with approximately 20% of genera. However, parasite load accounted for less than 0.1% of the total microbiome variance. DMR was found to be significantly associated with one principal component and three genera, explaining 1% of the variation in the microbiome at the apiary level. While four genera were found significantly associated with recapping, the trait did not account for a significant fraction of the microbiome variance. We believe these results are particularly robust given they were reached with two metrics of *V. destructor* load (VL_meta_ and VL_count_, Fig. 4, Fig. 5). Furthermore, three different compositionality-aware transformations of relative abundances yielded highly consistent associations between *V. destructor* traits and microbiome genera (Supp. Note 2).

The identity of the genera associated with *V. destructor* loads and the direction of their correlation with mite infestation levels provided ecological insights into host-microbiome interactions in honey bees. The majority of significant genera correlated positively with *V. destructor* load and comprised several pathogens, including the bacterial genus *Morganella*, which was shown to be vectored by *V. destructor* (Chen & Huang, 2025). The related genus *Providencia* (family *Morganellaceae*) was also correlated with *V. destructor* infestation levels. Although no reports have documented *Providencia* as a pathogen of honey bees, the genus includes species known to be pathogenic to insects (Galac & Lazzaro, 2011). By contrast, *V. destructor* load correlated negatively with the core bacterium *Bombilactobacillus* (family *Lactobacillaceae*). The beneficial impact of *Lactobacillaceae* spp. for mite control has already been experimentally demonstrated (Pitek et al., 2025; Tejerina et al., 2020). These results suggest that parasitism by *V. destructor* is associated with a shift in the composition of the honey bee microbiome toward dysbiosis (Maes et al., 2016). Although this pattern may partly reflect the increased abundance of the mite’s own microbiome in colonies with higher mite loads (Hubert et al., 2016; Marzec-Grządziel and Borsuk, 2026), it cannot explain the decline in the core symbiont, *Bombilactobacillus*. These findings are compatible with several non-exclusive explanations. Colonies harboring unbalanced microbial communities may be inherently more vulnerable or attractive to *V. destructor*. Conversely, *V. destructor* infestation may disrupt the microbiome, either directly through microbial and viral transfer during feeding, or indirectly by weakening the workers (Pusceddu et al., 2025; Warner et al., 2024) and thereby increasing the susceptibility of the colony to pathogenic and opportunistic taxa (Hubert et al., 2017).

Among the genera that were found to be significantly associated with resistance traits against the mite, the abundance of *Lactiplantibacillus* (family: *Lactobacillaceae*) was positively associated with recapping. This genus has been linked to behavioral changes in mice, and *Lactobacillaceae* has been linked to olfactory memorization and learning in honey bees (W.-H. Liu et al., 2016; Zhang et al., 2022a)—sensory capacities that are likely essential for the detection of *V. destructor*-infested brood cells (Mondet et al., 2020; Wang et al., 2026). Moreover, hygiene-performing bees have been shown to harbor higher abundances of *Apilactobacillus kunkeei*, another *Lactobacillaceae* member, and this family is involved in immune modulation (Motta & Moran, 2024; Tola et al., 2025). Individuals performing resistance behaviors may therefore benefit from increased *Lactobacillaceae* abundance both for pathogen defense and enhanced sensory detection.

In contrast to several previous studies (Almeida et al., 2023; Papp et al., 2022), the core gut microbiota was largely stable across the season in our dataset. Moreover, we did not detect the late-season rise of *Bartonella* and *Commensalibacter* previously described (Kešnerová et al., 2020; Papp et al., 2022). Seasonal signal was instead carried by environmental and transient taxa. *Apilactobacillus*, *Acinetobacter*, *Arsenophonus*, *Spiroplasma* and a few Enterobacterales decreased over the season and formed a distinct cluster in the association network, while *Serratia* and several plant taxa increased. Notably, three core gut genera were associated with year rather than season, suggesting that inter-annual variation may be more important than season for the core community. Geography had a moderate impact on the core microbiota: *Lactobacillus*, *Bifidobacterium* and *Snodgrassella* were each associated with a single region. *Bartonella* was significantly more abundant in Switzerland and Brittany, consistent with its lower abundance in warmer areas (Papp et al., 2022). Unlike previous studies, we found no regional association for *Apilactobacillus* and *Vairimorpha* (Papp et al., 2022; D’Alvise et al., 2019). Finally, plant taxa showed many region-specific prevalence patterns, pointing to the local environment as the main source of spatial variation.

Although most pathogens were too rare for formal modeling, their prevalence patterns were mostly coherent with known features of their epidemiology. First, the spread of *Vairimorpha ceranae* following its host shift from *Apis cerana* to *A. mellifera* was evident: *V. ceranae* was detected in France, Switzerland, Luxembourg and the Netherlands, but not *V. apis*. This goes further than what was previously observed in Germany (Gisder et al., 2010; Gisder et al., 2017). Conversely, *V. apis* was detected but *V. ceranae* was not in Sweden, which is consistent with earlier reports that *V. apis* remains dominant there (Forsgren & Fries, 2013). Second, our results fit the known pattern of secondary invasion by *Paenibacillus alvei* and *P. melissococcoides* after infection with *Melissococcus plutonius*, which causes European foulbrood (Forsgren, 2010; Ory et al., 2023). These three species formed a separate cluster in our co-abundance network and showed similar seasonal and spatial prevalence. By contrast, *Paenibacillus larvae*, which causes American foulbrood (Genersch, 2010), was rare and was not associated with this cluster. Third, our approach captured seasonal dynamics. *Spiroplasma apis*, first isolated from colonies affected by “May disease” (Mouches et al., 1983), and *S. melliferum* (Clark et al., 1985) were most prevalent in June and declined over the rest of the season. This matches the spring peaks reported in colonies in the United States (Schwarz et al., 2014). It is also consistent with bees picking up *Spiroplasma* spp. from flowers (Clark, 1982), since fewer flowers are available in late summer and autumn. However, not all of the results matched our expectations, and some of the findings regarding eukaryotic pathogens point to the limitations of our approach. For example, *Crithidia mellificae* was more prevalent than in previous reports, possibly because *Lotmaria passim* reads were assigned to *C. mellificae* (Schwarz et al., 2015; Ravoet et al., 2015). Similarly, the near-total absence of *Ascosphaera apis*, the causative agent of chalkbrood disease, which is widespread among bee larvae (Aronstein & Murray, 2010), may be due to gaps in the reference database. Therefore, metagenomic pathogen surveillance will require larger, more comprehensive reference databases for honey bee eukaryotic pathogens, as well as validation by targeted assays such as qPCR.

By repurposing sequencing data originally generated for host genetic analyses, we demonstrate that meaningful microbiome profiles can be recovered even when more than 90% of reads map to host genomes. The remaining few million non-bee reads per colony were sufficient to profile 80 genera plus an additional 10 pathogens, as well as *V. destructor* (Fig. 3C). In contrast to studies focusing on individual bee guts (Ellegaard & Engel, 2019; Prasad et al., 2025), comprehensive metagenomic analysis of pooled bee samples enabled us to capture the colony microbiome in a more holistic sense (Berg et al., 2020), encompassing the gut microbiota, microorganisms found in the honey bee hemolymph, environmental DNA found on the surface of honey bees or in their digestive tract such as pollen, as well as *V. destructor* mites and their microbiome (Fig. 1). Another methodological product of this approach is the metagenomic-based *V. destructor* load phenotype VL_meta_, derived from the ratio of reads assigned to *V. destructor* relative to honey bee reads. Despite its simplicity, VL_meta_ showed strong agreement with manually measured mite counts (Pearson *r* = 0.78) and a very high concordance with a previously established metric based on the ratio between *V. destructor* mtDNA and honey bee genomic DNA (Pearson *r* = 0.98; Eynard et al., 2024a). These results suggest that metagenomic-derived mite load estimates could provide a scalable, standardized, and observer-independent alternative phenotype to traditional count-based methods when sequencing data is available. Future work should evaluate the repeatability and heritability of VL_meta_, particularly in the context of breeding programs for *V. destructor* resistance (Guichard et al., 2020).

Because this dataset was not originally generated for microbiome analysis, it has several limitations. First, sequencing whole bees rather than dissected guts does not allow reads to be assigned to a specific compartment of the honey bee-associated microbiome (Fig. 1). In particular, mites present in the pooled samples carry their own microbiome, so associations between microbial taxa and *V. destructor* load may partly reflect mite-associated microbes rather than changes in the bee microbiome itself. This distinction is, however, partly artificial: bacteria are extensively shared and exchanged between mites and their hosts (Hubert et al., 2016; Marzec-Grządziel & Borsuk, 2026), making the mite–bee system microbially porous. Pooling workers, although more representative of the colony microbiome, masks individual-level variations, which may be more informative for detecting associations with behavioral traits, and could explain the few associations we found between resistance traits and the microbiome (this study, Tola et al., 2025). Short-read metagenomics, combined with a relatively low proportion of microbial reads, constrained our ability to resolve finer-grained taxonomic variation, particularly at species and strain levels. This variation is known to be functionally important within core gut lineages (Ellegaard & Engel, 2019). Furthermore, the absence of RNA sequencing data precluded the detection of RNA viruses such as the deformed wing virus, which is a major cause of colony decline closely associated with *V. destructor* infestation (Beaurepaire et al., 2020; Martin & Brettell, 2019). Future studies would therefore benefit from microbial DNA enrichment, metatranscriptomics, long-read sequencing, and assembly-based metagenomic methods to achieve greater taxonomic resolution.

In conclusion, while this study does not attempt to establish causality, it is the largest metagenomic analysis of honey bee microbiomes to date and provides robust, generalizable evidence of associations between microbiome composition, season, year, location, and *V. destructor* parasitism. The identified microbial taxa constitute valuable candidates for experimental work aimed at establishing causal mechanisms and developing microbiome-based strategies to enhance honey bee colony resilience. Beyond ecological insight, these findings carry practical implications: they may serve as markers of colony health, as targets for probiotics, and as a complementary criterion in selective breeding programs targeting *V. destructor* resistance, ultimately contributing to more sustainable honey bee health management.

## Acknowledgements

We would like to thank Sonia Eynard, Benjamin Basso, and Alain Vignal for providing valuable additional information regarding the samples of the BeeStrong project. We are also grateful to Julia Gustavsen, Julien Brunisholz, and the entire Scientific IT team of Agroscope for providing computational resources and support. Finally, we thank Alban Ramette for the fruitful discussions, as well as Charlotte Huyghe for her advice on metagenomic analyses and Tanja Herrmann for her valuable input in designing the figures.

## Author contributions

VR, BD, VD, MN, and PE conceptualized the study; VR, MN analyzed the data and created the figures; TL assisted with data analysis; BD, VD, and MN acquired funding for the study; VR wrote the first draft; all authors read, edited, and agreed to the final version; BD managed the project.

## Conflict of interest

The authors declare that they have no conflict of interest.

## Funding

This work was supported by the Swiss National Science Foundation (SNSF) [Grant Number 10000808].

## Data Availability

Raw sequences were made available by Sonia Eynard and collaborators (2024a) under the bioproject accession PRJNA1083455. The original metadata analyzed in this article is available here: https://doi.org/10.57745/HHE4CZ. Scripts and cleaned metadata used in this study are deposited to Zenodo: https://doi.org/10.5281/zenodo.21195665.

